# Silencing *NtSKP1* increases stomatal aperture, stomatal conductance, and net photosynthetic rate in tobacco

**DOI:** 10.64898/2026.12.17.775025

**Authors:** Delong Hu, Qing Hou

**Affiliations:** Department of Agronomy and Horticulture, Jiangsu Polytechnic College of Agriculture and Forestry, Jurong, Zhenjiang 212400, Jiangsu, China; College of Information Engineering, Nanjing Xiaozhuang University, Nanjing 211171, Jiangsu, China

**Keywords:** tobacco, *NtSKP1*, gene silencing, photosynthesis, transpiration, stomatal movement

## Abstract

**Background:** SKP1 is an adaptor in SCF (SKP1–CULLIN1–F-box) E3 ubiquitin ligase complexes, yet its physiological role in leaf gas exchange remains poorly understood.

**Aims:** This study aimed to examine the contribution of tobacco *NtSKP1* to stomatal function and carbon assimilation.

**Methods:** RNA interference was used to reduce endogenous *NtSKP1* expression in *Nicotiana tabacum* ‘Samsun NN’. Transcript abundance was measured by quantitative real-time PCR, and gas exchange parameters were assessed alongside epidermal impressions at full bloom.

**Results:** Three transgenic lines showed lower leaf transcript abundance than wild-type plants. At full bloom, all three lines had higher morning net photosynthetic rates and stomatal conductance. Impressions of the upper epidermis also revealed a higher mean pore width-to-length ratio in each line.

**Conclusions:** These results associate partial suppression of *NtSKP1* with wider stomatal apertures and greater net CO_2_ assimilation under the measurement conditions. They support a role for *NtSKP1* in regulating leaf gas exchange and raise the question of how this change affects water loss over the day.

**Highlights:** *NtSKP1* silencing increases stomatal aperture in tobacco.

RNAi lines show higher stomatal conductance and photosynthesis.

*NtSKP1* negatively regulates leaf gas exchange.

## Introduction

Stomata regulate the exchange of carbon dioxide and water vapour between the leaf and the atmosphere. Increasing pore width can facilitate CO_2_ entry into the leaf and sustain carbon assimilation when diffusion through the epidermis limits photosynthesis. The same change also increases the conductance of the leaf surface to water vapour. Its consequences for water loss depend on the vapour pressure difference between the leaf and the surrounding air. Aperture, stomatal conductance, net photosynthetic rate and transpiration therefore describe different aspects of the response. Measuring pore geometry alongside gas exchange can establish whether a change visible at the epidermis is also evident at the scale of the functional leaf (Lawson & Blatt, 2014).

Selective protein turnover offers one mechanism through which a leaf can adjust to a change in its environment. The ubiquitin-conjugation system transfers ubiquitin to target proteins through the successive action of activating, conjugating and ligating enzymes (Jentsch, 1992). In an SCF ubiquitin ligase, CULLIN1 provides a scaffold, the RING protein RBX1 recruits the ubiquitin-conjugating enzyme, and SKP1 links the scaffold to an F-box protein. The F-box protein recognizes particular substrates, so the identity of the protein assembled with SKP1 helps determine which targets can be ubiquitinated (Bai et al., 1996; Deshaies & Joazeiro, 2009; Zheng & Shabek, 2017). In plants, regulated degradation of signaling proteins can link hormone perception to changes in growth, as exemplified by the removal of repressors during gibberellin signaling (Santner & Estelle, 2010; Wang & Deng, 2011).

Early genetic studies identified functions for SKP1 in cell-cycle progression in yeast (Connelly & Hieter, 1996). In plants, Porat et al. (1998) detected an SKP1 homologue in orchid ovules and predominant expression of an Arabidopsis homologue in meristematic cells. Subsequent analysis of Arabidopsis SKP1-LIKE1 established a requirement for normal male meiosis (Yang et al., 1999). These developmental roles have implications for the interpretation of mature leaf phenotypes. A constitutive change in expression could affect the epidermis during leaf formation, the behavior of guard cells after leaf expansion, or both.

Several studies more directly implicate SKP1-containing complexes in plant water relations. Li et al. (2012) found that expressing wheat TSK1 in Arabidopsis increased sensitivity to abscisic acid (ABA) and altered stomatal opening. Chen et al. (2018) showed that tobacco plants expressing soybean GmSK1 lost less water under stress and exhibited enhanced tolerance to salinity and drought. In Arabidopsis, the F-box protein AtSKIP5 is highly expressed in guard cells, and loss of its function impairs ABA-induced closure (Zhang et al., 2025). AtSKIP5 occupies the substrate-recognition position in an SCF complex. An endogenous SKP1 adaptor in tobacco could influence several such complexes, making its physiological contribution difficult to predict from the phenotype of an individual F-box mutant.

Here we asked whether lowering endogenous *NtSKP1* expression in tobacco changes stomatal aperture and net carbon assimilation at flowering. We used RNA interference (RNAi) in the cultivar ‘Samsun NN’ and examined three transgenic lines alongside wild-type plants. We combined measurements of leaf transcript abundance, morning gas exchange and epidermal pore geometry to test whether the three levels of observation gave a consistent account of the leaf phenotype.

## Materials and Methods

### Plant Material and Growth Conditions

Seeds of *Nicotiana tabacum* ‘Samsun NN’ were sown in a greenhouse and grown at 28 °C under a 16 h light and 8 h dark photoperiod. For isolation of the tobacco target sequence, leaf tissue was collected when seedlings had reached the three-leaf stage. The tissue was frozen immediately in liquid nitrogen and stored at −80 °C before RNA extraction. Physiological comparisons were made later in development, at full bloom, using wild-type ‘Samsun NN’ as the reference for the transgenic lines.

### RNA Extraction and Cloning of *NtSKP1*

Total RNA was isolated from the leaf samples using a plant total RNA extraction kit (TaKaRa, China). First-strand cDNA was prepared with a reverse transcription kit from the same manufacturer. Primers YGSP3 and YGSP2 were designed from the deposited tobacco *NtSKP1* sequence (GenBank accession AY702087) and used to amplify the target from leaf cDNA. The identity of the amplification product was checked by DNA sequencing. Table 1 distinguishes the primers used for target amplification and vector assembly from those used to quantify the endogenous transcript.

**Table 1.**
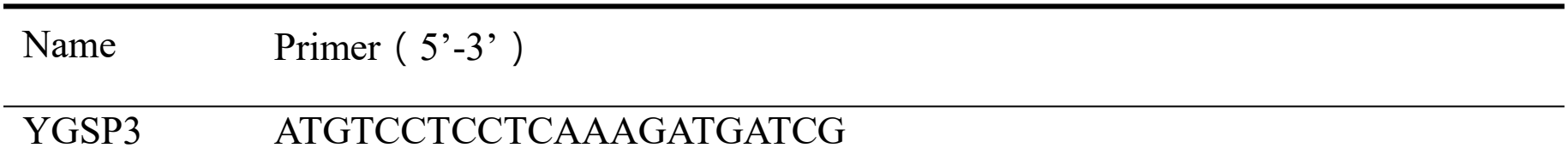
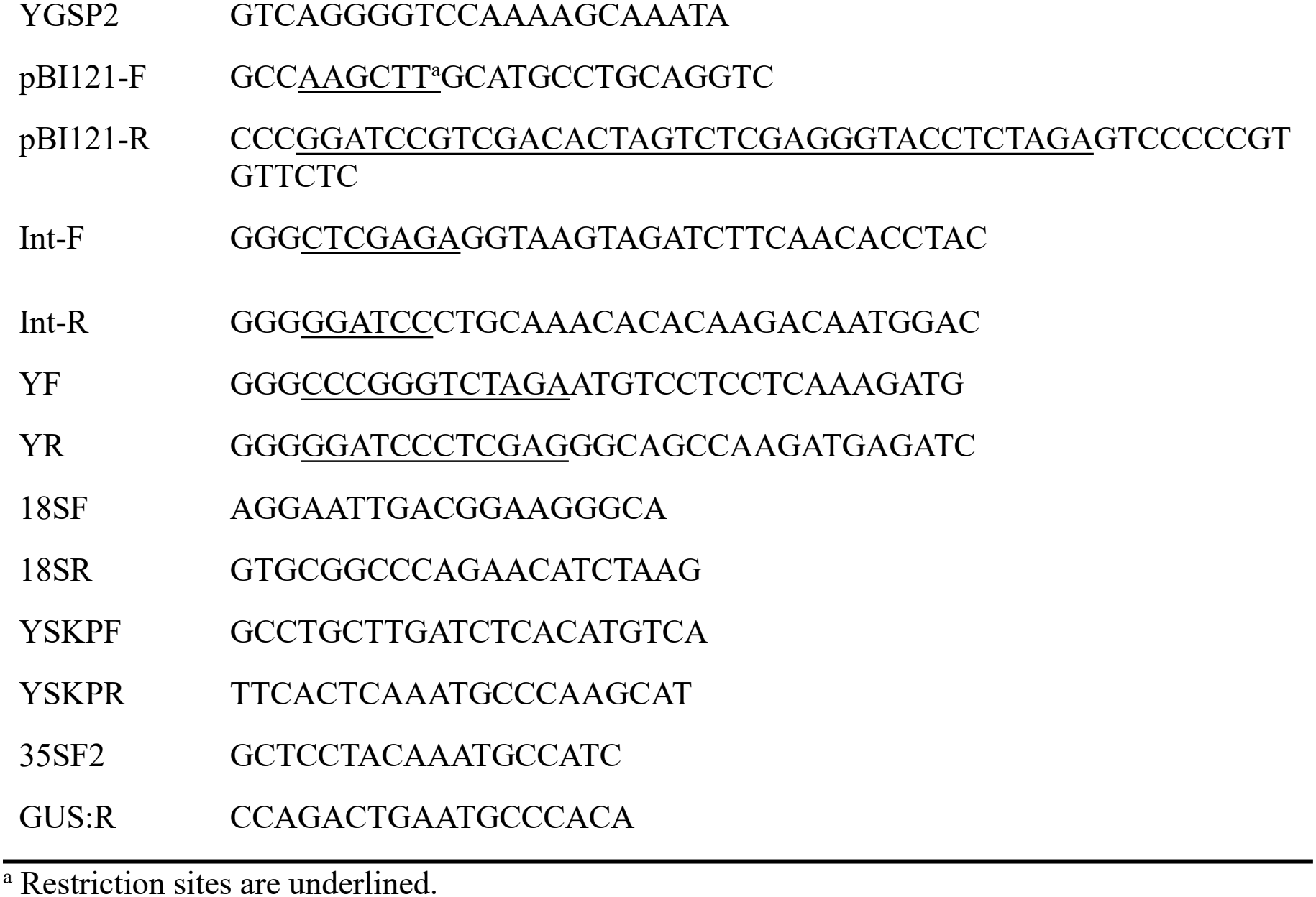
Primers used for *NtSKP1* RNAi vector construction and molecular analyses.

### Vector Construction

A multiple cloning site containing XbaI, KpnI, XhoI, SpeI, SalI, BamHI and SmaI was introduced downstream of the 35S promoter in pBI121 using primers pBI121-F and pBI121-R (Table 1, Fig. 1a). The third intron of Arabidopsis ACTIN11 (accession ATU27981) was amplified using Int-F and Int-R and inserted into the modified vector (Fig. 1b). A conserved fragment of *NtSKP1* amplified with YF and YR was then cloned on each side of the intron in opposite orientations. In the resulting expression cassette, the two copies of the tobacco fragment provide complementary arms in the same transcript, with the intervening intron serving as a spacer (Fig. 1c). Restriction digestion and DNA sequencing were used to examine the constructs during assembly.

**Fig. 1.**
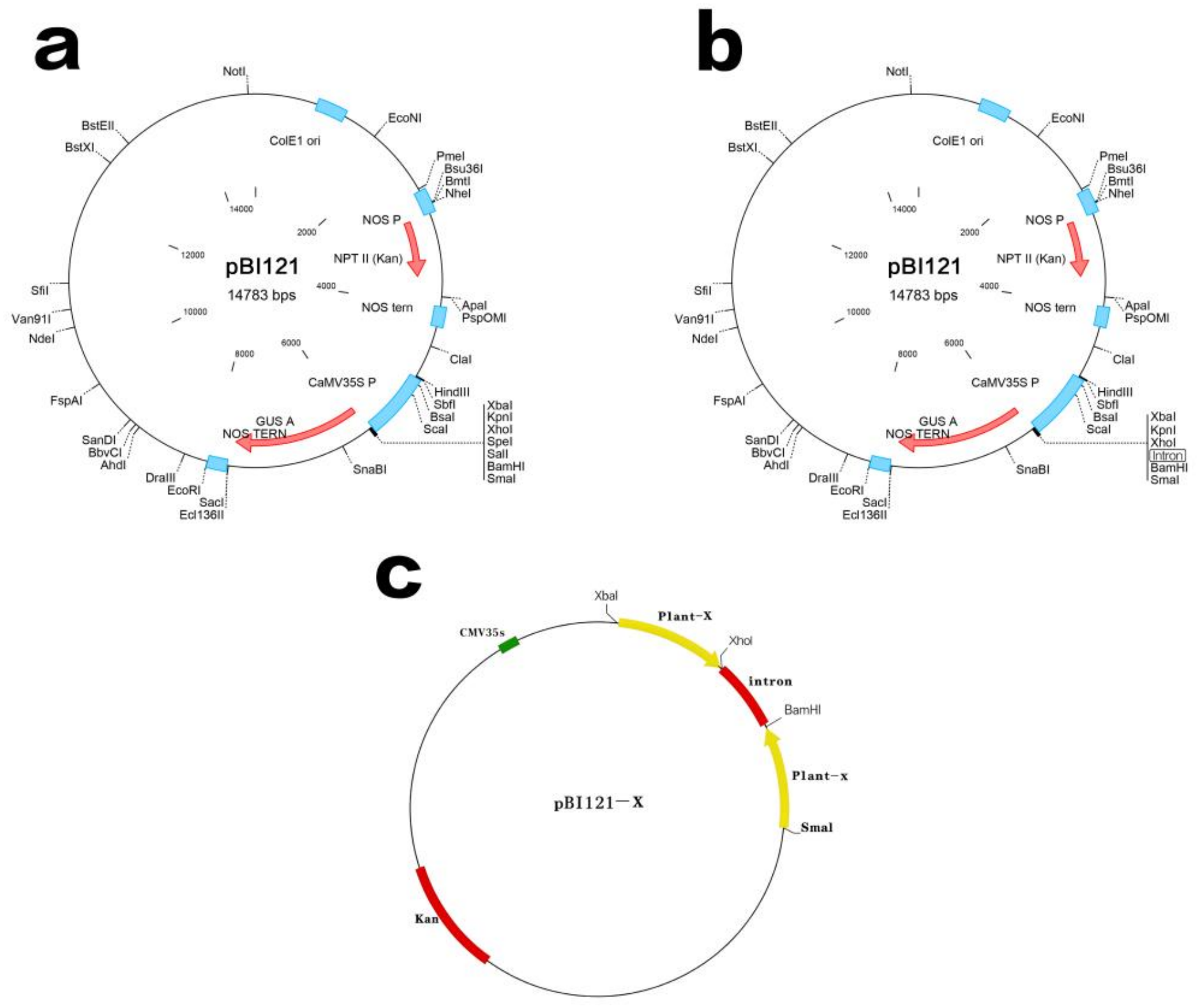
Construction of the *NtSKP1* RNAi vector. (a) Multiple cloning site introduced into pBI121. (b) Intron-containing intermediate. (c) Final vector with the *NtSKP1* inverted repeat.

**Fig. 2.**
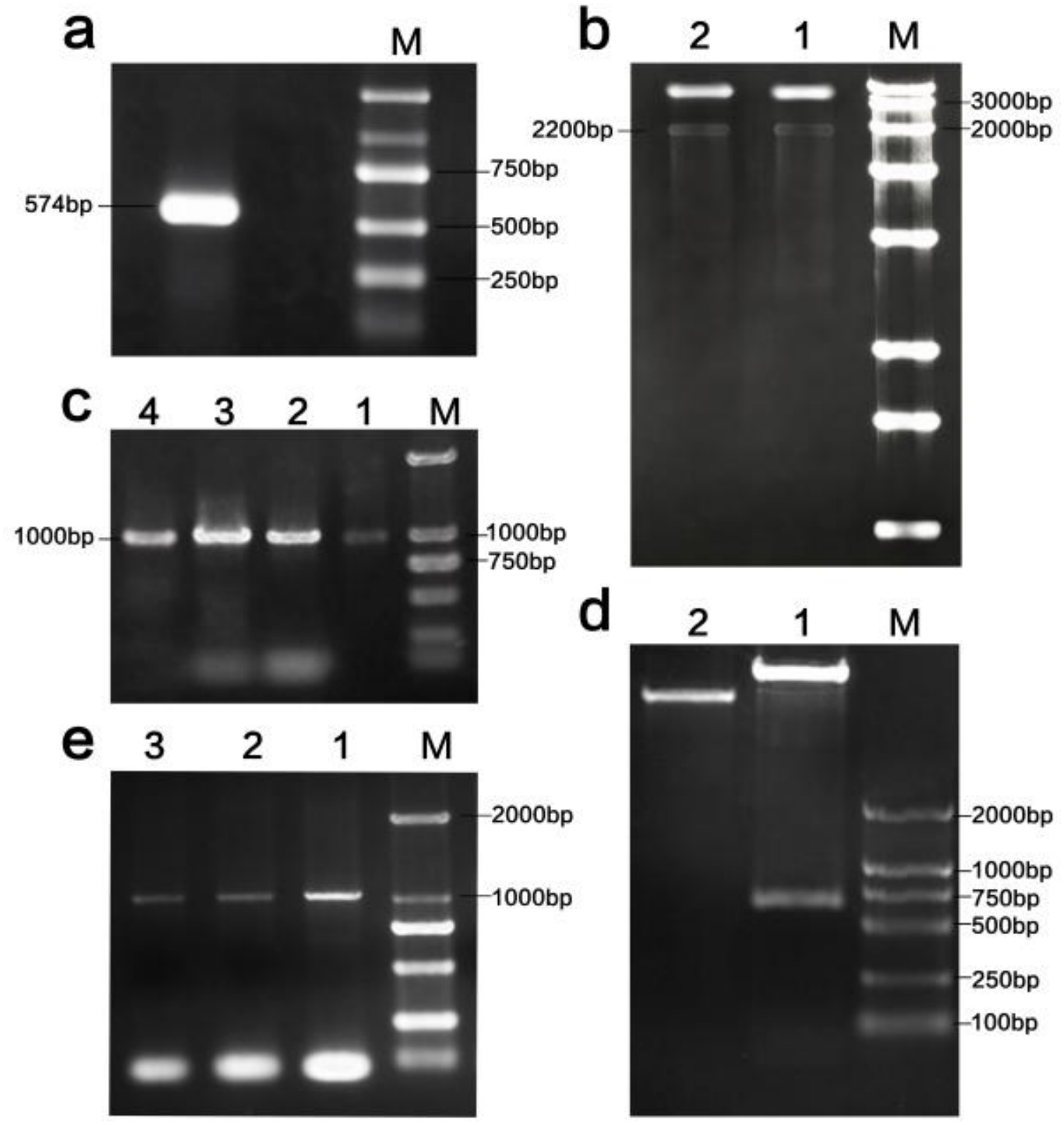
Molecular verification of the cloning steps. (a) *NtSKP1* cDNA amplification product. M, DNA size marker. (b) XhoI/EcoRI digestion of modified pBI121 (lanes 1–2). (c) PCR verification of the intron-containing intermediate (lanes 1–4). (d) XbaI-digested (lane 1) and undigested (lane 2) *NtSKP1* RNAi plasmid. (e) PCR verification of the final RNAi construct.

### Genetic Transformation

The completed construct was introduced into *Agrobacterium tumefaciens* strain EHA105 for transformation of tobacco leaf discs by the method of Horsch et al. (1985). Transformants were selected on Murashige and Skoog medium containing 100 mg/L kanamycin. Selected plants were transplanted into a mixture of nutrient soil and vermiculite (3:1). Primary transformants were screened by genomic PCR for the introduced sequence. Wild-type DNA and the RNAi plasmid provided the negative and positive comparison lanes, respectively (Fig. 3a). The designations T1, T2 and T3 identify the three transgenic lines compared throughout the expression and phenotypic analyses.

**Fig. 3.**
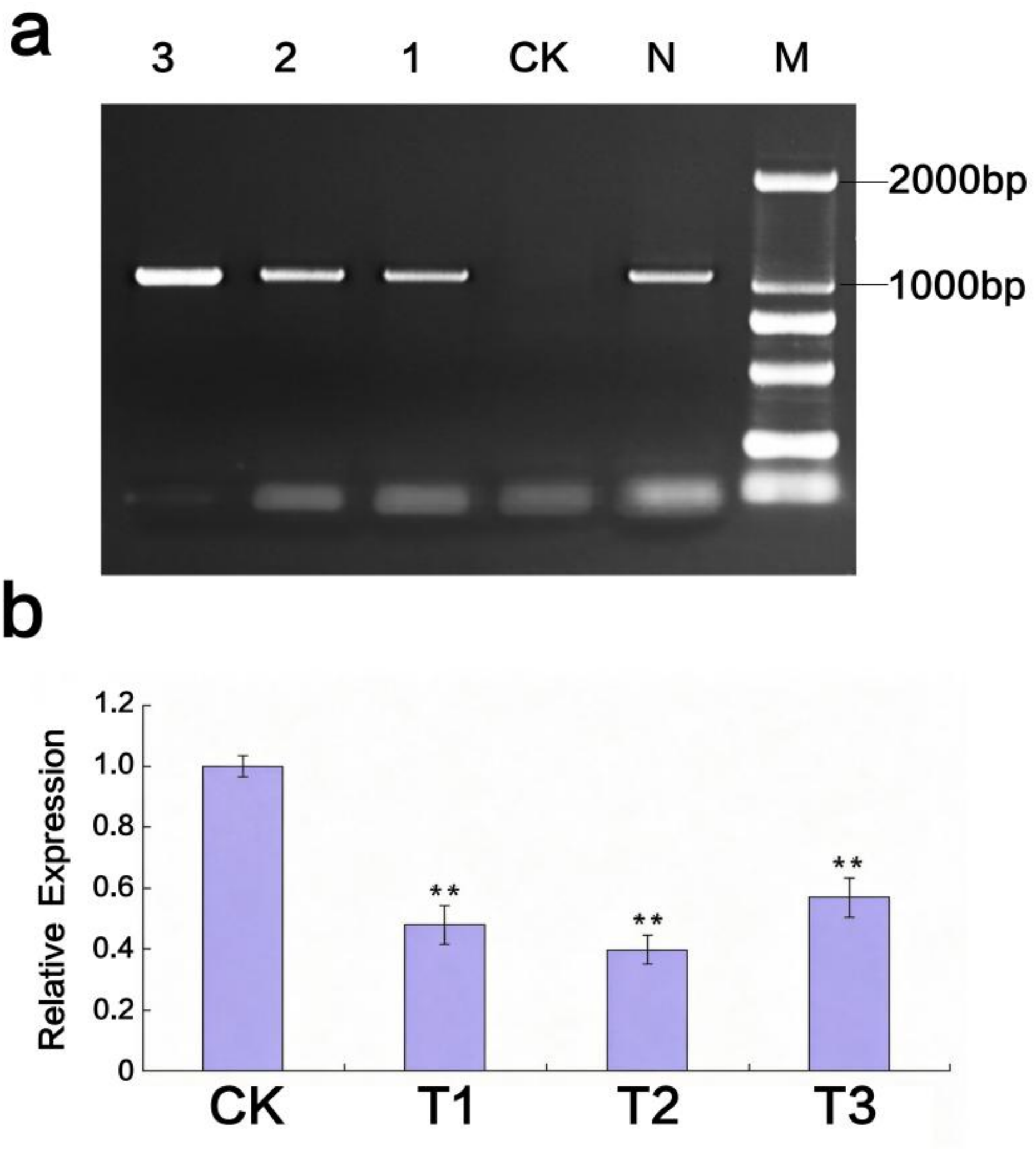
Molecular identification of transgenic plants. (a) Genomic PCR of lines T1–T3 (lanes 1– 3) and the wild type (CK). N, RNAi plasmid positive control. M, DNA size marker. (b) Relative *NtSKP1* transcript abundance normalized to 18S rRNA and expressed relative to CK. Error bars indicate SD. Double asterisks indicate differences from CK at *P* < 0.01.

### Quantitative Real-Time PCR

*NtSKP1* transcript abundance was measured with primers YSKPF and YSKPR. Tobacco 18S rRNA (GenBank accession AJ236016), amplified with primers 18SF and 18SR, served as the internal reference (Table 1). The thermal profile consisted of 3 min at 95 °C followed by 40 cycles of 15 s at 95 °C and 60 s at 60 °C. Relative abundance was calculated by the comparative threshold-cycle method (Livak & Schmittgen, 2001). For each sample, the reference threshold cycle was subtracted from the target threshold cycle. The resulting value was compared with that of the wild-type calibrator, and relative abundance was expressed as 2^−ΔΔCt^, with the wild-type value set to one.

### Leaf Gas Exchange

Net photosynthetic rate (Pn) and stomatal conductance (Gs) were measured with a CIRAS-2 portable photosynthesis system (PP Systems). At full bloom, functional leaves at positions three to five below the top of the main stem were selected for measurement between 10:00 and 11:00 a.m. These criteria confined the comparisons to a defined region of the canopy and a one-hour sampling window. Three readings were taken per leaf. Pn describes the net uptake of CO_2_ by the sampled leaf area, whereas Gs describes conductance through the stomatal pathway. Both variables were compared across the wild type and the three RNAi lines.

### Stomatal Aperture

Impressions were prepared from the upper (adaxial) epidermis using transparent nail polish, following the epidermal impression approach described by Gitz and Baker (2009). After the film had dried, it was lifted with adhesive tape and mounted on a microscope slide. The inner width and length of each measured pore were determined from the impression. Aperture was expressed as pore width divided by pore length, a dimensionless index that increases as a pore becomes wider relative to its long axis. The micrographs in Fig. 4d illustrate the structures measured, and Fig. 4c summarizes the index for each plant group.

**Fig. 4.**
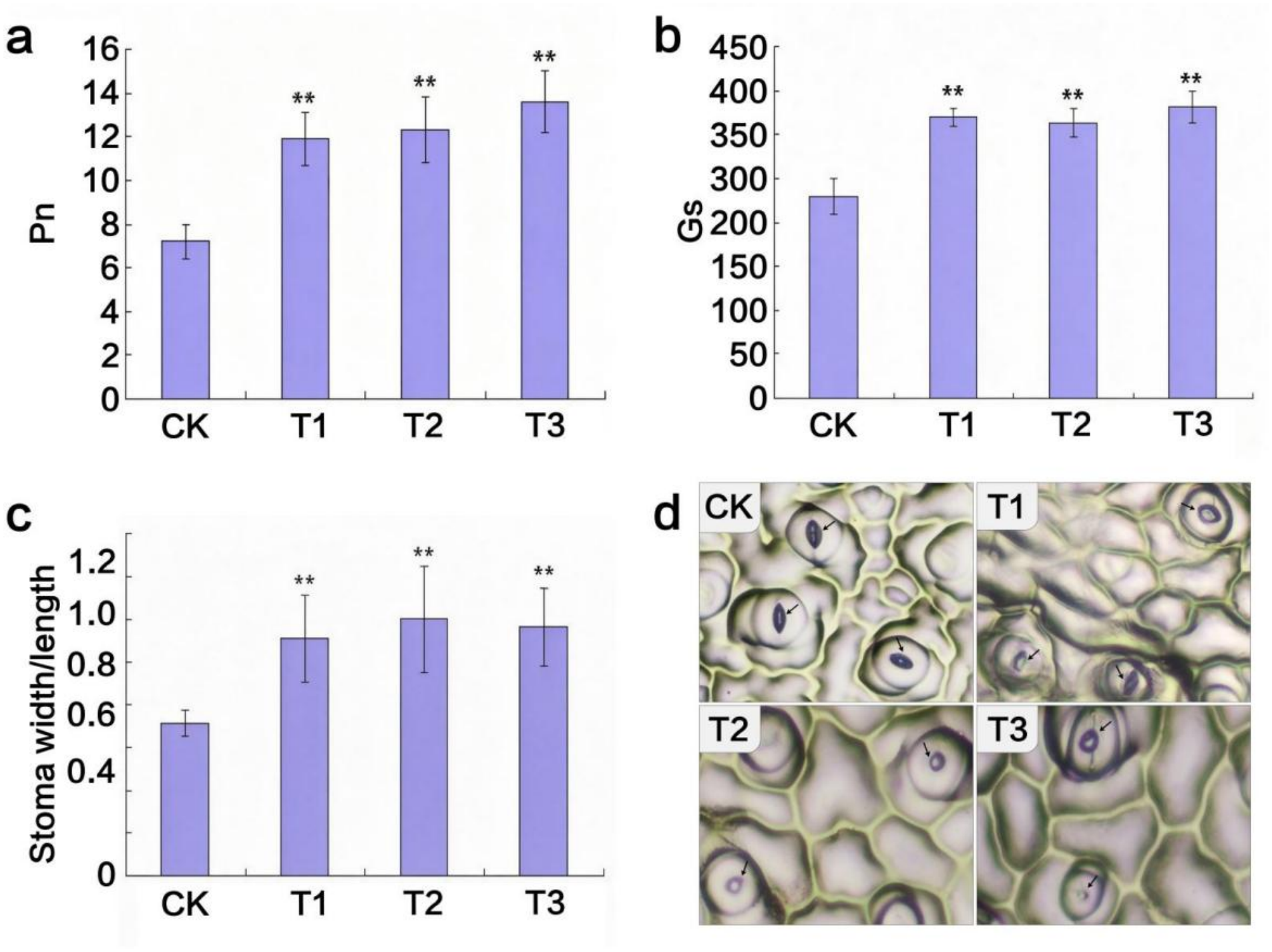
Leaf gas exchange and adaxial stomatal aperture in wild-type (CK) and transgenic (T1– T3) tobacco. (a) Net photosynthetic rate (Pn). (b) Stomatal conductance (Gs). (c) Ratio of pore width to pore length. Values are means of measurements (n = 3). Error bars indicate SD. Double asterisks indicate differences from CK at *P* < 0.01. (d) Representative epidermal impressions. Arrows indicate stomatal pores. Scale bars represent 10 µm.

### Statistical Analysis

Data are presented as means with standard deviations. The experimental design specified three biological replicates. The three instrument readings per leaf were repeated observations on that leaf. Group differences were evaluated by one-way analysis of variance in PASW Statistics 18, followed by Tukey’s multiple-comparison procedure. Significance was evaluated at *P* < 0.05 or *P* < 0.01. Double asterisks in Figs. 3 and 4 denote the reported comparisons with the wild type at *P* < 0.01.

## Results

### Amplification of *NtSKP1* and Verification of the RNAi Vector

Amplification from ‘Samsun NN’ leaf cDNA yielded a 574-bp *NtSKP1* product (Fig. 2a). Sequencing confirmed its identity and provided a tobacco-derived template for constructing the inverted repeat. The successive steps in vector assembly are shown schematically in Fig. 1 and are accompanied by the diagnostic gels in Fig. 2. Digestion of the modified pBI121 backbone and PCR of the intron-containing intermediate documented the stages preceding introduction of the tobacco fragments (Fig. 2b,c). Restriction digestion and PCR of the final plasmid provided complementary checks on the construct used for transformation (Fig. 2d,e).

### *NtSKP1* Transcript Abundance in Transgenic Plants

Genomic PCR detected the construct-associated product in the transgenic material, at the position indicated by the plasmid control. The corresponding band was absent from the wild-type lane (Fig. 3a). Transcript analysis then distinguished carriage of the construct from its expression phenotype. With the wild-type mean set to 1.0, relative *NtSKP1* abundance in the three lines ranged from approximately 0.4 to 0.6 (Fig. 3b). Each line differed from the wild type at *P* < 0.01. T2 had the lowest plotted mean and T3 the highest among the RNAi lines. All three lines retained detectable transcript, establishing partial suppression across the material used for the physiological comparisons.

### Gas Exchange and Stomatal Aperture at Full Bloom

All three RNAi lines exhibited greater net CO_2_ assimilation than the wild type during the morning measurement period (Fig. 4a, *P* < 0.01). Relative to the wild-type mean, the plotted Pn means were approximately 1.6-fold in T1, 1.7-fold in T2 and 1.9-fold in T3. Conductance increased in each of the same three lines (Fig. 4b, P < 0.01). Although T3 had the highest plotted means for both gas-exchange variables, T2 exhibited the greatest reduction in *NtSKP1* transcript. The ordering of the three means therefore did not show a monotonic relationship between the degree of transcript suppression and the magnitude of the assimilation response.

Adaxial epidermal impressions revealed a parallel change in pore shape. In the wild type, the mean width-to-length ratio was approximately 0.6, whereas the three transgenic means clustered near 0.9–1.0 (Fig. 4c, values estimated from the graph). Each comparison with the wild type was significant at *P* < 0.01. The representative micrographs show elongated apertures in the wild-type field and more rounded apertures in the transgenic fields (Fig. 4d). Thus, the leaf-level increase in conductance coincided with a measurable difference in the geometry of individual pores on the sampled surface.

## Discussion

Suppressing *NtSKP1* expression in ‘Samsun NN’ tobacco produced a consistent morning phenotype across three lines at flowering (Fig. 3 and 4). Leaves with reduced transcript abundance assimilated CO_2_ more rapidly, had higher stomatal conductance and bore wider pores relative to pore length (Fig. 4). The agreement between gas exchange and microscopy is particularly informative because the two assays measure different properties. Conductance integrates diffusion across the enclosed leaf area, while an impression records the geometry of individual pores on one surface. Together, the observations support a contribution of stomatal opening to the increase in carbon assimilation and identify endogenous *NtSKP1* as a candidate regulator of this response in tobacco.

One physiological explanation is that higher conductance relieved a limitation on CO_2_ delivery to the mesophyll. The effect on assimilation would then depend on how much additional CO_2_ the leaf could use under the prevailing light and biochemical conditions. A second possibility is that changes inside the leaf increased carbon demand and that stomatal opening accompanied this change. Tobacco provides a relevant example of the importance of internal diffusion. Flexas et al. (2006) altered expression of the aquaporin NtAQP1 and observed changes in net photosynthesis attributable to mesophyll conductance, even though assays of Rubisco activity did not explain the differences. In the present lines, assimilation responses to intercellular CO_2_ measured alongside chlorophyll fluorescence would help determine whether the higher Pn persists when differences in stomatal CO_2_ supply are accounted for.

ABA sensitivity offers a specific hypothesis for the wider apertures. Li et al. (2012) found altered ABA responses after modifying SKP1 activity in Arabidopsis, and Zhang et al. (2025) showed that a guard-cell-expressed F-box protein, AtSKIP5, promotes closure in response to ABA. A wild soybean SKP1-like protein has also been implicated in ABA sensitivity and alkaline-stress tolerance (Liu et al., 2015). These observations are consistent with an SCF-dependent contribution to guard-cell signaling, but the tobacco measurements leave open which F-box partner is involved and whether *NtSKP1* acts in guard cells themselves. Comparing closure from a common starting aperture across a series of ABA concentrations would distinguish a shift in hormone sensitivity from a difference in initial pore geometry. Following reopening after removal of the stimulus would further distinguish a defect in closure from enhanced opening.

The time of measurement matters for both interpretations. Stomata respond to light and internal signals on timescales that can differ from the response of assimilation. McAusland et al. (2016) showed that differences in the kinetics of light-induced stomatal responses influence both photosynthesis and water-use efficiency. A wider aperture at 10:00–11:00 a.m. could arise from earlier opening after dawn, a larger steady-state aperture, or slower closure after a change in irradiance. Rovira et al. (2024) identified a role for phytochrome-interacting transcription factors in the daily rhythm of stomatal movement. Other Arabidopsis studies connect light responses to guard-cell pH regulation through COP1 (Cha et al., 2024), and reactive oxygen species participate in several routes to stomatal closure (Qi et al., 2018; Liu et al., 2022). Tracking Pn and Gs through light transitions would test which phase of the response differs in the tobacco lines and establish how long the morning assimilation advantage persists.

The consequences for plant water use are equally dependent on conditions. An open pore provides a pathway for both CO_2_ uptake and water loss, but the transpiration flux depends on the vapour pressure gradient as well as conductance. The present study measured Gs and aperture without reporting a direct transpiration rate. A sustained increase in Gs could impose a water cost under high evaporative demand, whereas a brief rise during a period of carbon limitation could increase assimilation with a smaller cumulative water cost. Direct measurements of transpiration at known leaf-to-air vapour pressure differences, followed by whole-plant water use and biomass accumulation, would connect the morning phenotype to water-use efficiency over growth. This distinction also helps reconcile the present observations with the enhanced drought tolerance of tobacco expressing soybean GmSK1 (Chen et al., 2018). Stress survival and instantaneous carbon gain address different aspects of plant performance.

The molecular interpretation is constrained by the role of SKP1 as an adaptor. Reduced availability of an adaptor could affect turnover of several substrates, depending on the F-box proteins expressed in a given tissue. Other ubiquitin ligases can also influence leaf metabolism. For example, SP1 regulates chloroplast protein import during stress in Arabidopsis (Ling & Jarvis, 2015), and altered SKP1 expression affects lipid metabolism in the green alga *Chlamydomonas reinhardtii* (Deng et al., 2025). Neither observation identifies a tobacco *NtSKP1* substrate. Evidence for a direct mechanism would require connecting a tobacco F-box partner and its substrate to the aperture phenotype. Because the RNAi construct targets a conserved region, measuring expression of closely related tobacco transcripts would also clarify the contribution of *NtSKP1* specifically.

Finally, pore width relative to length does not capture stomatal density, absolute pore dimensions or the contribution of the lower epidermis. These features may help explain why the rank order of transcript abundance did not predict the rank order of Pn among the RNAi lines (Fig. 3 and 4). Measurements of pore dimensions and density on both surfaces, combined with guard-cell-specific restoration of *NtSKP1* expression, would distinguish developmental changes in the epidermis from a change in the regulation of mature pores. The present evidence establishes that partial suppression of *NtSKP1* is associated with wider adaxial apertures and higher morning CO_2_ assimilation in flowering tobacco. Whether this phenotype improves cumulative carbon gain depends on how stomata respond as light and water availability change over the day.

## Data and materials availability

All data supporting the findings of this study are available within the article. The plant materials and plasmids generated during this study are available from the corresponding author upon reasonable request.

## Ethical standards compliance

This article does not contain any studies with human participants or animals performed by any of the authors.

## References

Bai, C., Sen, P., Hofmann, K. et al. (1996) SKP1 connects cell cycle regulators to the ubiquitin proteolysis machinery through a novel motif, the F-box. Cell, 86(2), 263–274. 10.1016/S0092-8674(00)80098-7

Cha, S., Min, W. K. & Seo, H. S. (2024) Arabidopsis COP1 guides stomatal response in guard cells through pH regulation. Communications Biology, 7(1), 150. 10.1038/s42003-024-05847-w

Chen, Y., Chi, Y., Meng, Q. et al.(2018) GmSK1, an SKP1 homologue in soybean, is involved in the tolerance to salt and drought. Plant Physiology and Biochemistry, 127, 25–31. 10.1016/j.plaphy.2018.03.007

Connelly, C. & Hieter, P. (1996) Budding yeast SKP1 encodes an evolutionarily conserved kinetochore protein required for cell cycle progression. Cell, 86(2), 275–285. 10.1016/S0092-8674(00)80099-9

Deng, X. D., Wang, M., Liu, S. H.et al. (2025) Effects of the skp1 gene of the SCF complex on lipid metabolism and response to abiotic stress in Chlamydomonas reinhardtii. Frontiers in Plant Science, 16, 1527439. 10.3389/fpls.2025.1527439

Deshaies, R. J. & Joazeiro, C. A. P. (2009) RING Domain E3 Ubiquitin Ligases. Annual Review of Biochemistry, 78, 399–434. 10.1146/annurev.biochem.78.101807.093809

Flexas, J., Ribas-Carbó, M., Hanson, D. T. et al. (2006) Tobacco aquaporin NtAQP1 is involved in mesophyll conductance to CO2 in vivo. The Plant Journal, 48(3), 427–439. 10.1111/j.1365-313X.2006.02879.x

Gitz, D. C. & Baker, J. T. (2009) Methods for creating stomatal impressions directly onto archivable slides. Agronomy Journal, 101(1), 232–236. 10.2134/agronj2008.0143N

Horsch, R. B., Fry, J. E., Hoffmann, N. L. et al. (1985) A Simple and General Method for Transferring Genes into Plants. Science, 227(4691), 1229–1231. 10.1126/science.227.4691.1229

Jentsch, S. (1992) The ubiquitin-conjugation system. Annual Review of Genetics, 26, 179–207. 10.1146/annurev.ge.26.120192.001143

Lawson, T. & Blatt, M. R. (2014) Stomatal size, speed, and responsiveness impact on photosynthesis and water use efficiency. Plant Physiology, 164(4), 1556–1570. 10.1104/pp.114.237107

Li, C., Liu, Z., Zhang, Q. et al. (2012) SKP1 is involved in abscisic acid signalling to regulate seed germination, stomatal opening and root growth in Arabidopsis thaliana. Plant, Cell & Environment, 35(5), 952–965. 10.1111/j.1365-3040.2011.02464.x

Ling, Q. & Jarvis, P. (2015) Regulation of chloroplast protein import by the ubiquitin E3 ligase SP1 is important for stress tolerance in plants. Current Biology, 25(19), 2527–2534. 10.1016/j.cub.2015.08.015

Liu, A., Yu, Y., Duan, X. et al. (2015) GsSKP21, a Glycine soja S-phase kinase-associated protein, mediates the regulation of plant alkaline tolerance and ABA sensitivity. Plant Molecular Biology, 87(1), 111–124. 10.1007/s11103-014-0264-z

Liu, H., Song, S., Zhang, H. et al. (2022) Signaling transduction of ABA, ROS, and Ca2+ in plant stomatal closure in response to drought. International Journal of Molecular Sciences, 23(23), 14824. 10.3390/ijms232314824

Livak, K. J. & Schmittgen, T. D. (2001) Analysis of Relative Gene Expression Data Using Real-Time Quantitative PCR and the 2-ΔΔCT Method. Methods, 25(4), 402–408. 10.1006/meth.2001.1262

McAusland, L., Vialet-Chabrand, S., Davey, P. et al. (2016) Effects of kinetics of light-induced stomatal responses on photosynthesis and water-use efficiency. New Phytologist, 211(4), 1209–1220. 10.1111/nph.14000

Porat, R., Lu, P. & O’Neill, S. D. (1998) Arabidopsis SKP1, a homologue of a cell cycle regulator gene, is predominantly expressed in meristematic cells. Planta, 204(3), 345–351. 10.1007/s004250050265

Qi, J., Song, C. P., Wang, B. et al. (2018) Reactive oxygen species signaling and stomatal movement in plant responses to drought stress and pathogen attack. Journal of Integrative Plant Biology, 60(9), 805–826. 10.1111/jipb.12654

Rovira, A., Veciana, N., Basté-Miquel, A. et al. (2024) PIF transcriptional regulators are required for rhythmic stomatal movements. Nature Communications, 15(1), 4540. 10.1038/s41467-024-48669-4

Santner, A. & Estelle, M. (2010) The ubiquitin-proteasome system regulates plant hormone signaling. The Plant Journal, 61(6), 1029–1040. 10.1111/j.1365-313X.2010.04112.x

Wang, F. & Deng, X. W. (2011) Plant ubiquitin-proteasome pathway and its role in gibberellin signaling. Cell Research, 21(9), 1286–1294. 10.1038/cr.2011.118

Yang, M., Hu, Y., Lodhi, M. et al. (1999) The Arabidopsis SKP1-LIKE1 gene is essential for male meiosis and may control homologue separation. Proceedings of the National Academy of Sciences, 96(20), 11416–11421. 10.1073/pnas.96.20.11416

Zhang, T., Wang, K., Li, X. et al. (2025) Regulation of Stomatal Responses to Pathogen and Drought Stress by the F-Box Protein AtSKIP5. Molecular Plant Pathology, 26(3), e70074. 10.1111/mpp.70074

Zheng, N. & Shabek, N. (2017) Ubiquitin Ligases: Structure, Function, and Regulation. Annual Review of Biochemistry, 86, 129–157. 10.1146/annurev-biochem-060815-014922

